# Periodic and aperiodic EEG components differentially link to subjective mind-wandering

**DOI:** 10.64898/2026.12.09.772507

**Authors:** Martina Kopčanová, Gregor Thut, Christian Keitel, Christopher S.Y. Benwell

## Abstract

Sustained attentional engagement is often accompanied by subjective reports of decreasing attentional focus over time and increased instances of mind-wandering, when thoughts drift away from the task at hand. Previous studies have linked instances of mind-wandering to states of increased EEG alpha (8-13 Hz) power, suggesting alpha may represent a useful neural performance monitor. However, the apparent association may only arise because both mind-wandering reports and alpha power increase systematically with time-on-task, rather than because they are directly related to each other. Here, we tested this notion in EEG recordings of 31 human participants performing a visual discrimination task for approximately 1 hour, including infrequent ‘on-task’ attention (or mind-wandering) probes. In line with previous studies, mind-wandering reports were positively correlated with pre-stimulus alpha power, and we also found a novel negative relationship between mind-wandering reports and peak alpha frequency. Crucially though, when we controlled for time-on-task in the analyses, the relationships between mind-wandering and both alpha power and frequency became statistically non-significant. A systematic review of 25 previous studies investigating links between mind-wandering and alpha power revealed that almost none had adequately controlled for time-on-task as a potential confound. In contrast to alpha features, the aperiodic EEG component predicted mind-wandering reports even after controlling for time-on-task. Taken together, these results reshape our understanding of the neural processes underlying instances of mind-wandering, challenging the notion of alpha activity as a viable neural performance indicator, and suggesting that aperiodic activity may be better poised to fulfil this function.

## 1 Introduction

When engaging in daily activities, our attention often drifts away from the task(s) at hand to unrelated thoughts, an experience known as ‘mind-wandering’. Although we usually continue to perform tasks sufficiently in such states, mind-wandering is associated with an increased risk of mistakes and accidents (Gil-Jardiné et al., 2017). Ongoing research efforts have investigated neural signatures associated with these ‘off-task’ states with the goal of developing wearable technologies that may allow for their detection (Dhindsa et al., 2019).

Studies examining the relationship between fluctuations in brain state and mental experience have identified activity in the alpha-band (8-13Hz) of the electroencephalogram (EEG) as one of the most promising neural signatures of mind-wandering (Thielking et al., 2026; Arnau et al., 2020; J. W. Y. Kam et al., 2022; Macdonald et al., 2011; Compton et al., 2019; Groot et al., 2021). Specifically, when participants perform monotonous visual decision-making tasks in paradigms that measure mind-wandering with intermittent attentional report probes, higher alpha power tends to be correlated with increased mind-wandering (i.e., less on-task attention) (Thielking et al., 2026). Relatedly, pre-stimulus alpha power has been shown to inversely correlate with perceptual awareness ratings (Benwell et al., 2017; Benwell et al., 2022; Craddock et al., 2017; Iemi et al., 2017; Iemi and Busch, 2018; Kloosterman et al., 2019; Limbach and Corballis, 2016) and decision confidence (Samaha and Postle, 2017; Iemi et al., 2022; Wöstmann et al., 2019). These findings suggest that alpha power could be useful for online monitoring of task focus in contexts where inattention can have critical consequences.

However, both EEG alpha power (Benwell et al., 2019; Kopčanová et al., 2025) and subjective mind-wandering reports (Arnau et al., 2020; Compton et al., 2024; Conrad and Newman, 2021; Macdonald et al., 2011) have been shown to systematically increase with time-on-task. This raises the possibility that the apparent relationship between them may not reflect a direct link capturing genuine moment-to-moment fluctuations, but rather a correlation driven by a shared temporal trend. Additionally, most studies to date have focused on alpha power. It remains unknown whether spontaneous fluctuations in alpha frequency, linked to functions such as processing speed (Grandy et al., 2013) and the temporal resolution of perception (Samaha and Postle, 2015), track fluctuations in mind-wandering.

Another unanswered question relates to whether mind-wandering relevant EEG changes are primarily reflected in oscillatory (i.e., periodic) activity or whether background 1/f-like (aperiodic) activity also contributes. In classical spectral analysis, alpha power represents a mix of both oscillatory and aperiodic activity (Donoghue, Haller, et al., 2020; Donoghue, Dominguez, and Voytek, 2020). Oscillations are defined as ‘bumps’ of activity over and above the aperiodic background slope, with the two superimposed in the power spectrum. The aperiodic component itself has been linked to cognitive functions (e.g., Boudewyn et al., 2025; see Preston et al., 2026 & Hemmerich et al., 2026 for reviews), including attentional processes (Waschke et al., 2021; Cazares et al., 2026). However, it remains unclear whether aperiodic EEG features contribute to the relationship between alpha and mind-wandering, or whether aperiodic features themselves track mind-wandering states independently of alpha oscillations.

Here, we analysed EEG recorded during performance of a visual discrimination task with intermittent probes of on-task attention to investigate the relationships between mind-wandering and both periodic and aperiodic EEG features, as well as the potential confounding influence of time-on-task. The on-task probes required participants to rate their level of attention on a continuous scale from fully off-task (1) to fully on-task (10). Before accounting for time-on-task, subjectively reported on-task attention was negatively associated with alpha power and positively with peak frequency. However, when time-on-task was taken into account, both relationships disappeared. A systematic review of previous studies reporting relationships between alpha activity and mind-wandering found that almost none had explicitly controlled for time-on-task in their analyses. Hence, it is possible that alpha activity and mind-wandering correlate simply because they both drift with time-on-task, rather than alpha representing a genuine index of attentional state. Alternatively, a third latent variable that changes with time-on-task may be driving these relationships. In contrast, both the aperiodic offset and exponent tracked fluctuations in mind-wandering independently of time-on-task, thus potentially providing a more direct link between ongoing broadband brain activity and attentional state.

## 2 Methods

### 2.1 Participants

The data underlying the current study come from the same data set analysed in Kopčanová et al. (2025). However, in Kopčanová et al. (2025) we did not analyse relationships between EEG activity and the intermittent subjective attention probes. Hence, the relationships investigated here have not been published before. The initial sample size, before data processing, was *N* = 37 (27 female, 34 right-handed, age: M = 22.7, range = 18-35). All participants provided written informed consent according to the Declaration of Helsinki and were financially compensated for their time (£20). The study was approved by the Research Ethics Committee at the University of Dundee (UoD-SHSL-PSY-TPG-2022-220).

### 2.2 Task and experimental design

Participants completed a 2-alternative forced choice (2-AFC) discrimination task (adapted from Benwell et al., 2022) with both single-trial confidence ratings and intermittent ‘on-task’ attention ratings, whilst 32-channel EEG was recorded. They were required to discriminate numbers from letters and report confidence in their decisions (see Figure 1). On-task ratings were obtained every 6–18 trials (equivalent to approximately every 30-90 seconds, *∼*11 trials (55s) on average). On-task ratings were given on a continuous scale of 1–10, where a rating above 5 indicated graded on-task attention and a rating below 5 indicated graded off-task attention, or mind-wandering.

**Figure 1.**
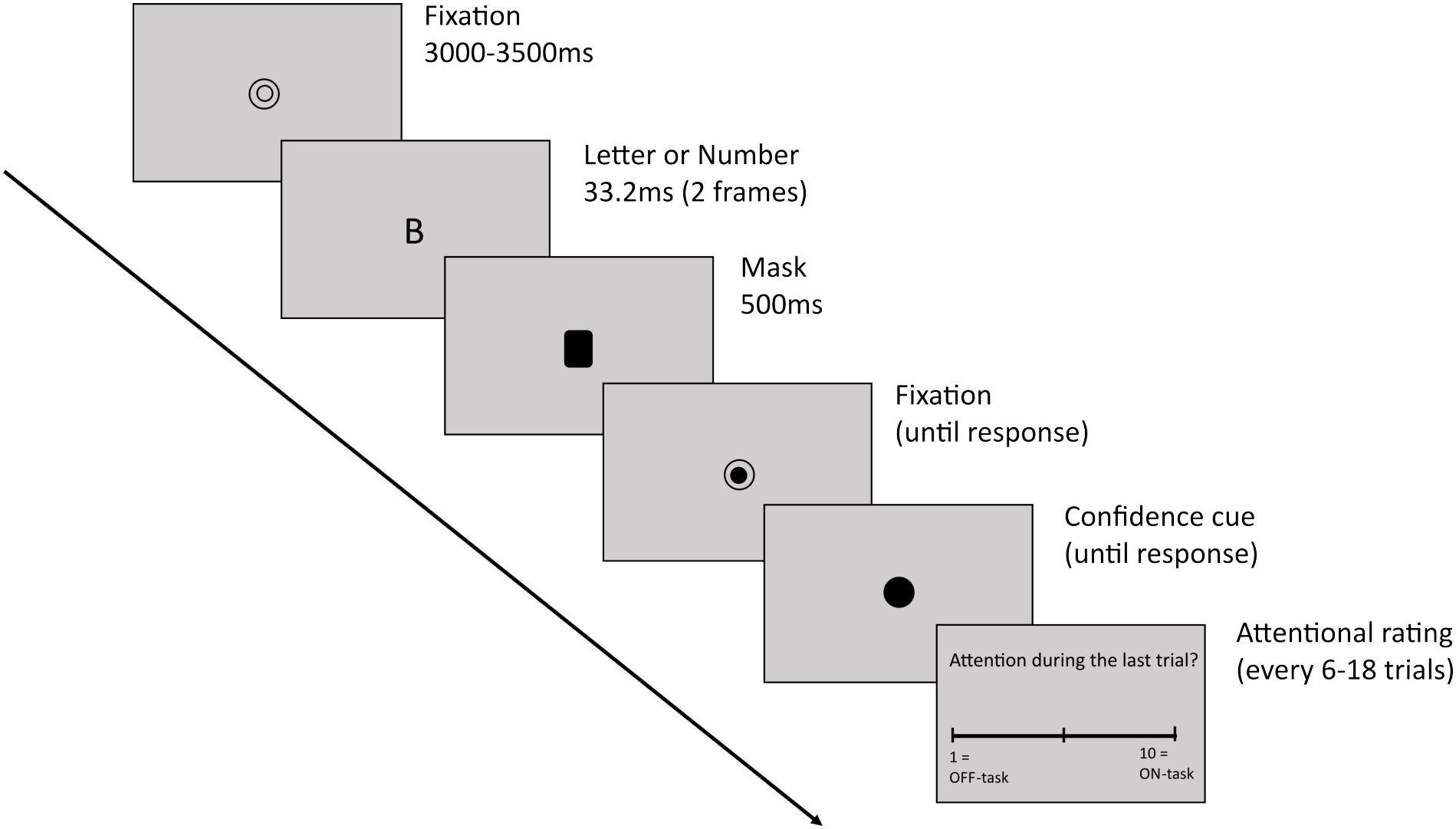
Task design. The task began with a fixation circle presented for a varying duration of 3000-3500ms on a grey background. It was followed by the stimulus (either a number or a letter) presented for *∼*33ms and quickly masked with an overlay of all possible letters and numbers for 500ms. Participants could respond immediately. A half-filled fixation circle remained on the screen until they responded and was followed by a black filled circle indicating that a confidence rating should now be given. On a subset of trials participants also rated their on-task attention on a continuous scale from 1 to 10. This figure has previously been published in Kopčanová et al. (2025).

We used the PsychoPy software (Peirce et al., 2019) to present stimuli on a 53×30cm monitor with 1920×1080 resolution and 60Hz refresh rate. Recordings took place in a sound-attenuated booth in our local EEG laboratory. Participants sat 57cm from the screen and the room was dimly lit. Each trial began with a black fixation circle (1×1 cm) on a grey background presented for a duration randomly varying between 3000-3500ms. The fixation was followed by the stimulus (2×1.3 cm), either a letter randomly selected from 18 consonants (B, C, D, F, G, H, J, K, L, M, N, P, R, S, T, V, X, Z) or a number selected from digits 1-9. Number or letter presentations were equiprobable. The stimuli were briefly presented for 2 frames (*≈* 33.3ms), and immediately masked with an overlay of all possible letters and numbers (duration = 500ms, 2×1.3 cm). We created five difficulty levels by varying the opacity of the stimuli in PsychoPy to the following levels (hardest to easiest): 0.075, 0.15, 0.225, 0.3, 0.375. This range of stimulus contrast levels was selected after running a behavioural pilot with 15 levels (0.05-0.4, in increments of 0.025) and selecting the range with optimal psychometric functions. The mask was followed by a response-cue fixation circle (half-filled circle) that stayed on the screen until the participants made their 1st-order response. They were required to press ‘a’ if they saw a number, or ‘s’ if they saw a letter. 1st-order responses were made with the left hand. Afterwards, a confidence-cue fixation appeared (fully filled circle) and remained on the screen until participants rated their confidence. To do so, participants pressed ‘k’ if they were confident in their choice or ‘l’ if they were not confident. Confidence ratings were made with the right hand. There were 900 trials in total, split into 5 blocks of 180 trials and the trial order was fully randomised within blocks. On 15 trials within each block (75 trials total), an attentional rating scale appeared after the participants rated their confidence. Participants were asked to what extent they were focused on or off the task during the preceding trial on a scale of 1 to 10 (1 = complete off-task attention, 10 = complete on-task attention). These ‘on-task’ probes were spaced every 6-18 trials (with delays sampled from a uniform distribution). To familiarise themselves with the task, all participants completed 20 practice trials at the beginning of the experiment and received feedback on their performance. The training was repeated until the participants understood the task. They were encouraged to give speeded responses whilst trying to remain as accurate as possible. Overall, the experiment took *∼*2-2.5 hours including the EEG set-up. Participants took self-paced breaks between blocks.

### 2.3 Participant Exclusions

Before statistical analysis, pre-processing of the on-task rating data and behaviour was carried out. Both the behavioural measures and the rating data were obtained only from the trials that survived the trial exclusions during the EEG cleaning steps, as outlined below. One participant was excluded from the study at this stage due to chance performance throughout the task (mean proportion correct = 50%). Additionally, the ratings were visually inspected and ceiling performance thresholds were set for participant exclusion. Specifically, a participant was excluded if they reported the highest task focus in *>* 90% of their on-task probes, leaving too little variance in the data. This led to the further exclusion of a total of 5 participants, resulting in *N* = 31 for the present analysis. 23 participants (of the final 31) were female, mean age was M = 22.42 (*±*3.87 SD), range = 18-32. 29 participants were right-handed, 14 wore prescription glasses and, on average, participants reported sleeping 7.39 hours the night before the experimental session. The on-task ratings were z-scored within each participant prior to all statistical analyses.

### 2.4 EEG acquisition and pre-processing

We recorded continuous EEG with a 32-channel ActiveTwo system (Biosemi, The Netherlands) at 512Hz sampling rate. We placed the scalp electrodes according to the 10-20 International system. Two electrooculographic (EOG) electrodes were additionally placed at the outer canthi of each eye (horizontal EOG), and two more above and below the right eye (vertical EOG). We pre-processed the EEG data offline with custom-written scripts in MATLAB (R2022a) (Mathworks, USA), using Fieldtrip (Oostenveld et al., 2011) and EEGLAB (Delorme and Makeig, 2004) functions. A zero-phase 2nd-order Butterworth filter was used to apply low-pass (100Hz) and high-pass (0.5Hz) filters to the data. We then obtained 4-second epochs spanning from –2.5 to 1.5 seconds relative to stimulus onset for every trial. Excessively noisy channels were removed without interpolation after visual inspection (sample mean = 0.22 removed channels, range = 0-3). Next, we average-referenced the data and removed excessively noisy trials with a semi-automated artefact rejection procedure. Noisy trials were selected based on 1) extreme amplitudes (*±*75 *µ*V), 2) joint probability (‘pop_jointprob’ (Delorme and Makeig, 2004), with 3.5 SD single-channel limit and 3 SD for global limit), 3) kurtosis (local threshold 5 SD, global threshold 3 SD, ‘pop_rejkurt’ (Delorme and Makeig, 2004)), and 4) visual inspection. We then used the ‘runica’ function in EEGLAB (Delorme and Makeig, 2004) to run an independent component analysis (ICA) using the default settings. Afterwards, we used the Multiple Artifact Rejection Algorithm (MARA) (Winkler et al., 2011) to semi-automatically remove the components corresponding to ocular and muscle activity, or transient channel noise. Any remaining noisy epochs were then removed, resulting in an average of 870 (out of 900 trials) being retained per participant (range = 824-897). Lastly, we interpolated any removed channels using spherical splines (Perrin et al., 1989) to facilitate group analyses and plotting topographies.

### 2.5 Calculating EEG measures of interest

#### Single-trial alpha power and peak frequency

To obtain single-trial power spectra for each pre-stimulus (–1 to 0s) period, we used an FFT applied to the Hanning-tapered data using the ‘mtmfft’ function in Fieldtrip (Oostenveld et al., 2011). Prior to the FFT, data were zero-padded to a length of 10s to achieve a 0.1Hz frequency resolution across the range of 1-40Hz. Single-trial power spectra were then averaged across all 32 electrodes and used for spectral parameterisation. We used the stable version of the ‘specparam’ toolbox (formerly known as ‘fooof’; Donoghue, Haller, et al., 2020) to isolate the periodic and aperiodic activity in the power spectra. Parameterisation was applied to the frequency range of 3-40Hz, using the ‘fixed’ mode, with a peak detection threshold of 2 SD, peak width limits set to 2-15Hz, and a maximum number of to-be-detected peaks of 4, similar to previous studies (Donoghue, Dominguez, and Voytek, 2020; Donoghue, Haller, et al., 2020; Robertson et al., 2019; Kopčanová et al., 2024). The single trial fits were very good overall for the pre-stimulus spectra (grand mean *R*^2^ (error) = 0.924 (0.139)), with a range of *R*^2^ = 0.645-0.985 across participants. The parameterised spectra were used to identify single-trial oscillatory peaks falling into an extended alpha range (6-15Hz). Where an alpha peak was detected (pre-stimulus: mean = 823 trials, range = 671-889), we extracted its centre frequency (calculated by ‘specparam’).

#### Spectral estimation and pre-processing for full-spectrum analysis

For each participant, single-trial pre-stimulus power spectra were obtained from the cleaned EEG data using a Fast Fourier Transform with a 1-Hz frequency resolution. Analyses were restricted to the 1–30 Hz range. Only trials immediately preceding an on-task probe (and surviving the artefact-rejection pipeline outlined above) were retained. To improve signal-to-noise ratio and to capture the slowly-varying nature of attentional state (Macdonald et al., 2011), power on each probe trial was averaged across the probe trial and the four preceding trials, separately for each electrode and frequency bin. The 5-trial averaging window was chosen based on the frequency of our on-task probes such that a given window would only capture the activity preceding a given on-task probe. The resulting power values were log_10_-transformed independently at every electrode–frequency combination to approximate normality, and on-task ratings were z-scored within each participant prior to modelling.

#### Aperiodic features

The final analysis tested whether subjective on-task ratings link to the aperiodic EEG component. The single-trial power spectra at 0.1-Hz frequency resolution were averaged over the probe trial and the four immediately preceding trials (a 5-trial window = approximately 25 seconds). The window averaging was performed to improve signal-to-noise ratio, the quality of ‘specparam’ fits, and to account for the fact that attentional states are assumed to span several trials (Macdonald et al., 2011). This resulted in one mean power spectrum per probe and per channel, allowing us to reduce single-trial spectral noise and keep the power estimates temporally close to the on-task probes. The probe spectra were then parameterised using the ‘specparam’ algorithm with the MATLAB fooof_mat wrapper. The spectra were modelled in the *‘fixed’* aperiodic mode (without a spectral knee), in which the aperiodic component in log-log space is a straight line:

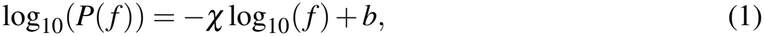

where *P*(*f*) is the power at frequency *f* , *χ* is the aperiodic exponent (the slope of the power spectrum, steeper spectra – larger exponent), and *b* is the offset (intercept). The following settings were used: aperiodic_mode = fixed, f_range = 2-40Hz, peak_width_limits = 2-15 Hz, max_n_peaks = 4, peak_threshold = 2 SD. For every probe × electrode the fit returned the aperiodic parameters (offset, exponent), the modelled aperiodic spectrum, the model error, and the *R*^2^ goodness-of-fit. Overall, the grand mean *R*^2^ = 95.28% (range of participant means = 88.18–97.70%) and the mean error = 0.112 (range of participant means = 0.108–0.122). Before fitting any statistical models, all aperiodic fits were screened for quality. A conservative trial/probe rejection threshold was used, where any trial/probe with at least one electrode with *R*^2^ *<* 0.5 was removed from the analysis. Across the 31 analysed participants this removed 12 / 2249 probes (0.5 %), leaving 2237 probe observations in total. After cleaning, on-task ratings were z-scored within participants over the retained trials.

### 2.6 Statistical analyses

To test the relationships between trial-by-trial on-task ratings and both behavioural and neural measures, we fit a series of linear and generalised linear mixed-effects models using MATLAB’s Statistics and Machine Learning Toolbox. All models were fit using maximum likelihood estimation to allow for direct model comparison.

#### 2.6.1 Behavioural analysis

First, we tested the relationship between on-task ratings and behavioural measures to confirm whether participants had used the rating scale as expected. We expected to see better performance, faster responses and higher confidence ratings on trials with higher on-task ratings. We tested for time-on-task effects on on-task ratings by fitting a mixed-effects model using on-task ratings as the outcome and trial order as a fixed-effect predictor, with by-participant random intercepts and slopes. Trial order was subsequently included in all behavioural models as a covariate to control for time-on-task effects.

Response times (z-scored within participant) were modelled as a function of on-task ratings and trial number as fixed effects, with a random intercept and random slope for on-task ratings by participant, to account for individual differences in both baseline response speed and the strength of the mind-wandering-RT relationship. Accuracy and confidence (both binary) were modelled using generalised linear mixed-effects models with a binomial distribution and logit link function, with on-task ratings and trial number as fixed effects and a random intercept by participant. All model equations can be seen below:

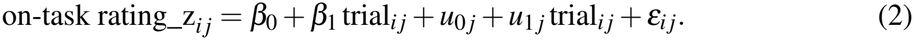

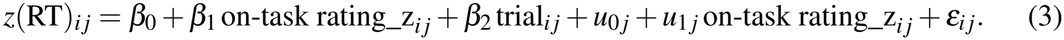

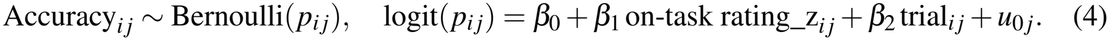

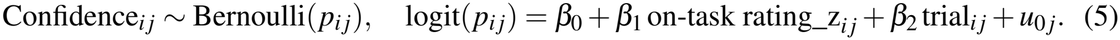

Where applicable, *i* indexes probe trials and *j* indexes participants; *u*_0_ *_j_* and *u*_1_ *_j_* are by-participant random intercepts and random slopes (where applicable); *p_i j_* is the probability of a correct response (Accuracy) or confident response (Confidence); and *ε_i j_* is the residual error term for the Gaussian models (Equations 2 and 3).

#### 2.6.2 Alpha power and frequency analysis

Next, we examined the relationships between alpha activity and mind-wandering. Alpha power was computed as the sum of absolute power across 8-13 Hz and averaged across all scalp electrodes. To improve signal-to-noise ratio and to account for the fact that attentional states are assumed to span several trials (Macdonald et al., 2011), we also averaged alpha power across five trials preceding the respective on-task probe. The alpha measure was log-transformed before statistical analysis.

To test the relationship between pre-stimulus alpha power and mind-wandering, we fit two linear mixed-effects models predicting log10 alpha power from on-task ratings, with and without trial number as an additional covariate. Both models were fit using maximum likelihood estimation to allow for direct comparison. In both models, the on-task ratings were included as both a fixed effect and a random slope by participant, allowing the strength of the alpha-mind-wandering relationship to vary across individuals. The simpler model included only on-task ratings as a fixed effect predictor:

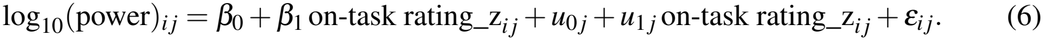

The extended model additionally included trial number as a fixed-effect covariate to control for systematic time-on-task drifts in alpha power, and a corresponding by-participant random slope:

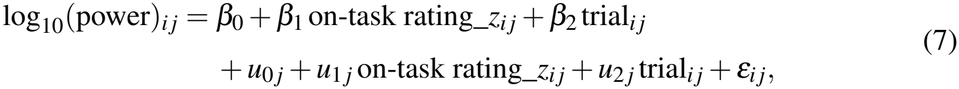

where *i* indexes probe trials and *j* indexes participants; *u*_0_ *_j_*, *u*_1_ *_j_*, and *u*_2_ *_j_* are by-participant random intercepts and random slopes for on-task ratings and trial number (with an unstructured covariance), and *ε_i j_* is the residual error.

The two models were formally compared using a likelihood ratio test, with the test statistic and associated *p*-value used to determine whether the inclusion of trial number significantly improved the model fit. The same procedure was used to test the relationship between alpha peak frequency and on-task ratings.

We chose to enter the EEG measure as an outcome, and behavioural measures and on-task ratings as predictors, to allow us to estimate EEG-behaviour relationships from one model instead of building separate models for each behavioural outcome. This approach allowed us to minimise computational load in the follow-up mass-univariate analyses. To test that our chosen order of outcome and predictor variables did not affect the overall results, we also fit the mind-wandering-alpha models with on-task ratings as the outcome and alpha power or frequency as the predictor. The overall results of the two approaches did not differ.

To confirm that the relationship between on-task ratings and pre-probe EEG was not an artefact of co-varying task behaviours, we refit the preceding-window models (alpha power, log_10_; peak alpha frequency, Hz) adding four trial-level behavioural covariates as fixed effects: response times (*z*-scored), confidence and accuracy, and stimulus contrast. This also allowed us to test if alpha activity related to subjective (on-task ratings, confidence) and/or objective (response times, accuracy) measures of behaviour. Each model included a random intercept per participant and was fit by maximum likelihood (*N* = 2,249 trials, 31 participants); each measure was again fit both without and with trial number as an index of time-on-task (Table 3).

#### 2.6.3 Full-spectrum (1-30 Hz) analysis

A spatially and spectrally resolved analysis was carried out to explore whether any attention-power relationships could be identified beyond the alpha band. We extended the band– and channel-averaged analysis described above to the full frequency *×* electrode space which allowed us to localise the relationship between mind-wandering and oscillatory power across both the frequency spectrum of 1-30 Hz (1 Hz frequency resolution) and the scalp. The aim was to test whether trial-by-trial fluctuations in on-task ratings predicted pre-stimulus log-power, while controlling family-wise error across the joint frequency–electrode space using a non-parametric cluster-based permutation procedure adapted from FieldTrip (Maris and Oostenveld, 2007).

At each of the *N*_chan_ *× N*_freq_ electrode–frequency bins, linear mixed-effects models were fit to the trial-level data using MATLAB’s fitlme (Statistics and Machine Learning Toolbox) with maximum likelihood estimation, mirroring the band-averaged analysis with behavioural controls described above. The simpler model included on-task rating as a fixed-effect predictor of log-power, together with the other four behavioural measures (accuracy, RT(z), confidence, and contrast) with by-participant random intercepts. The second model additionally included a fixed effect of trial order. For both models, the *t*-statistic, regression coefficient, and uncorrected *p*-value associated with the on-task-rating fixed effect were stored for every electrode–frequency bin, yielding two-dimensional observed *t*-maps and *β*-maps of the attention effect across the joint spectral–spatial space. Model fits that failed to converge were treated as missing values. To accelerate the *∼N*_chan_ *×N*_freq_ model fits, computation was parallelised across frequency bins using MATLAB’s Parallel Computing Toolbox.

Following the standard mass-univariate cluster framework (Maris and Oostenveld, 2007), electrode-frequency bins whose observed *t*-statistic exceeded a two-tailed cluster-forming threshold were considered candidate cluster members. The threshold was set at the critical *t*-value corresponding to a two-tailed *α* = 0.05 on a *t* distribution with *df* = *N*_obs_ *− N*_sub_ *−* 2 degrees of freedom, where *N*_obs_ is the total number of probe trials across participants. Spatially and spectrally adjacent bins with a t-value exceeding the critical threshold were grouped into clusters for positive and negative effects, separately.

Neighbouring electrodes were defined using FieldTrip’s ft_prepare_neighbours function with the biosemi32_neighb template, resulting in a binary *N*_chan_ *× N*_chan_ adjacency matrix. Neighbouring components in the joint frequency-electrode space were identified with a custom implementation of FieldTrip’s clustering algorithm. For a component to be included in a cluster, it was required to have at least one significant neighbour in frequency and/or space. The cluster-level test statistic was computed as the sum of the *t*-statistics of all bins belonging to a given cluster, computed separately for positive and negative clusters.

Statistical significance of the observed clusters was assessed against an empirical null distribution generated by Monte Carlo permutation shuffling. On each of *N*_perm_ iterations, on-task ratings were randomly shuffled *within* participants, preserving their within-subject distribution, the marginal participant-level structure, and the empirical relationships of trial number and behaviour to power. The full mass-univariate pipeline, LME fitting at every electrode–frequency bin and cluster identification, was repeated on the permuted data. For each permutation, the maximum positive cluster mass and the minimum (most negative) cluster mass were retained, generating two null distributions corresponding to the maximum-statistic family-wise correction. Two-tailed cluster-corrected *p*-values were computed as the proportion of permutations in which the maximum (or minimum) null cluster mass equalled or exceeded (in absolute terms) the observed cluster mass. Clusters with a corrected *p*-value below 0.05 were considered statistically significant. All reported analyses used *N*_perm_ = 1000 permutations.

### 2.7 Systematic review of previous alpha-mind-wandering studies

We conducted a systematic review of studies that examined the relationship between subjective reports of mind-wandering (i.e., on-task attention) and EEG alpha power. Our aim was to identify whether previous studies on this topic accounted for time-on-task in their analysis. The review was based on the systematic review reported by Thielking et al. (2026), a recently published study of alpha-power effects on mind-wandering. Their study used the following inclusion criteria: analysis of neurotypical participants with no specialised training, ongoing measure of alpha power (e.g., pre-probe window), immediate non-retrospective reports of attentional state, no baseline correction on alpha power, no periodic-episode alpha quantification. We adopted these same criteria for our review. We extracted the eyes-open studies identified by Thielking et al. (2026) and additionally conducted an identical PubMed search for the period from January to June 2026 to identify any new literature that might have been published since the publication of Thielking et al. (2026). The following keywords were used to search abstracts and titles: (spontaneous OR pre-stimulus OR prestimulus OR ongoing OR preprobe OR pre-probe) AND (Alpha OR *α* OR 10 Hz OR 8–12 Hz OR 7-14 Hz) AND (variability OR oscillations OR fluctuations OR activity OR rhythmic OR power OR amplitude) AND (subjective attention OR mind-wandering OR mind wandering OR task-focused OR lapses OR misses). The search identified six potentially relevant articles. However, none of these met the inclusion criteria. The final systematic review sample therefore consisted of the 24 studies identified by Thielking et al. (2026), plus the Thielking et al. (2026) study itself. For all studies included, we investigated whether time-on-task trends were controlled or accounted for when assessing the relationship between subjective attention and alpha power. This could include, but was not limited to, statistically controlling for time-on-task or trial order using covariates, or de-trending the on-task rating or EEG data.

### 2.8 Aperiodic analysis

Both aperiodic offset and exponent were tested against on-task ratings independently, using an identical pipeline: Mass-univariate linear mixed effect models with cluster-based permutation testing were used, similar to the 1-30Hz spectral analysis described above. However, due to the lack of a frequency dimension, the aperiodic version of this analysis used clustering across a single (electrode) dimension, with clusters formed only if any two (or more) neighbouring electrodes showed a significant effect. The linear mixed-effects models were fit with MATLAB’s fitlme (maximum likelihood estimation) as follows:

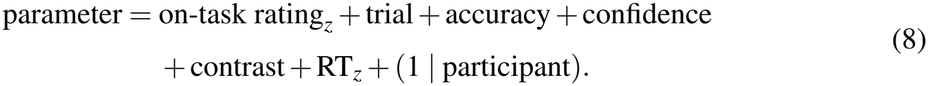

## 3 Results

### 3.1 Subjective attention and behaviour

First we investigated how ratings of on-task (in)attention (mind-wandering) related to objective measures of task performance and subjective confidence using linear mixed effect models. Figure 2 shows the relationships between subjective on-task ratings and task performance measures.

**Figure 2.**
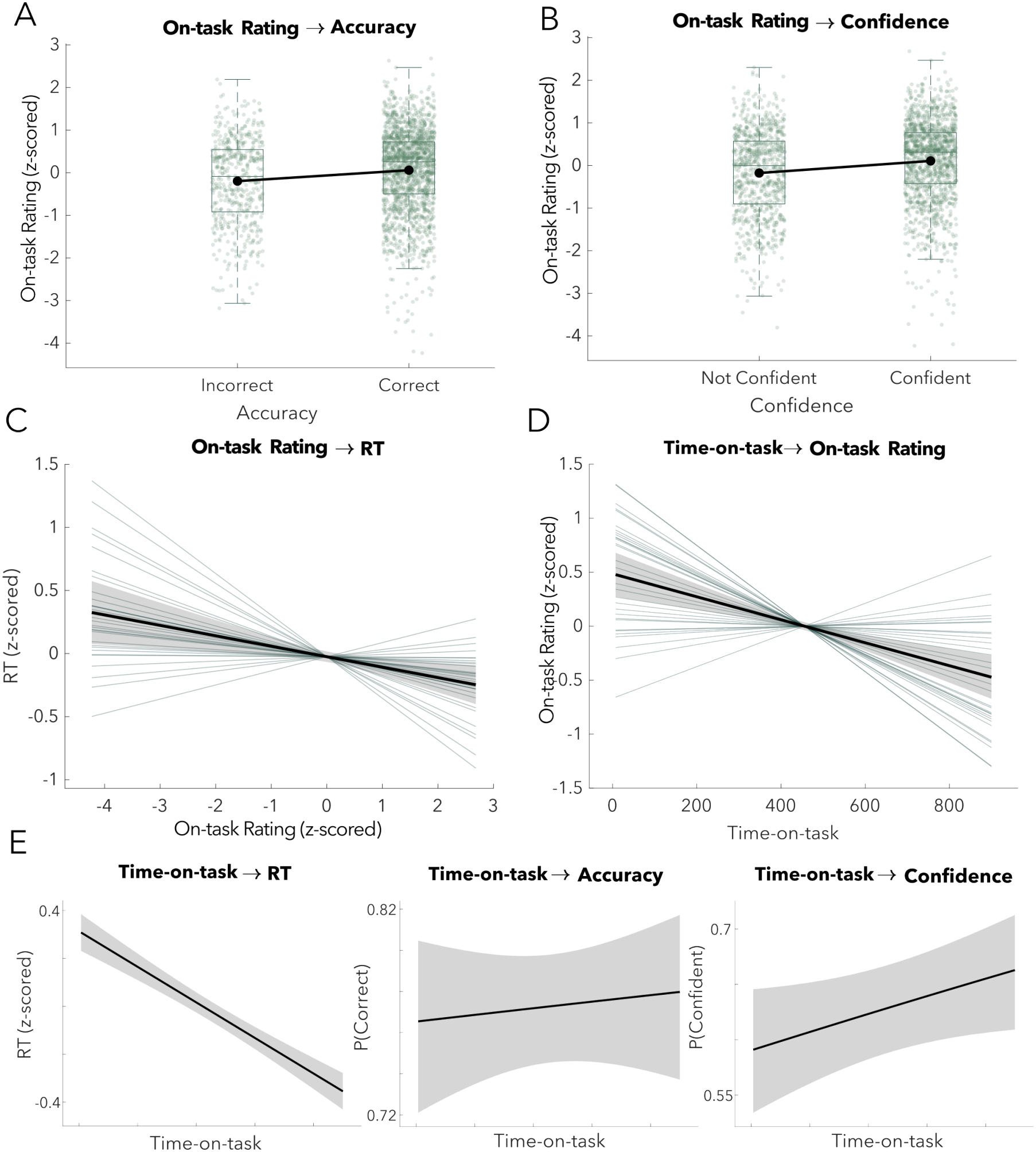
Mind-wandering-behaviour relationships. A-B Trial-level on-task ratings (z-scored) plotted separately for each level of accuracy and confidence. The black dots represent group-level mean rating per response type. For all boxplots the central boxplot lines correspond to the median, the upper box edges correspond to the 0.75 quantile and the lower edges represent the 0.25 quantile. The whiskers represent the non-outlier maximum and minimum values. C Mind-wandering effect on RT (standardised) after controlling for time-on-task, with time-on-task held at its mean. D Time-on-task effect on on-task ratings. Both C and D are plotted based on the mixed effect models fit to test the relationship between on-task ratings and RT/time-on-task respectively. Each panel shows per-participant fit lines (thin coloured lines; conditional predictions including participant-specific random intercepts and slopes), the population-level fixed-effect prediction (thick black line), and its 95% confidence interval (grey band). To emphasise variability in slopes rather than intercepts, individual lines are centred so that random-intercept offsets are removed and all lines pivot through the group mean. E Model-predicted z-scored reaction time, probability of a correct response, and probability of a confident response as a function of trial number. Black lines show the fixed-effect slope estimates, and the shaded bands show the 95% confidence intervals. mind-wandering-alpha power relationship was no longer significant, *b* = 0.001, *t*(2246) = 0.19, *p* = .849 after time-on-task was controlled for in the model. Model comparison using a likelihood ratio test indicated that the model including time-on-task provided a significantly better fit to the data than the model without it, *χ*^2^(4) = 328.06, *p <* .001.

**Figure 3.**
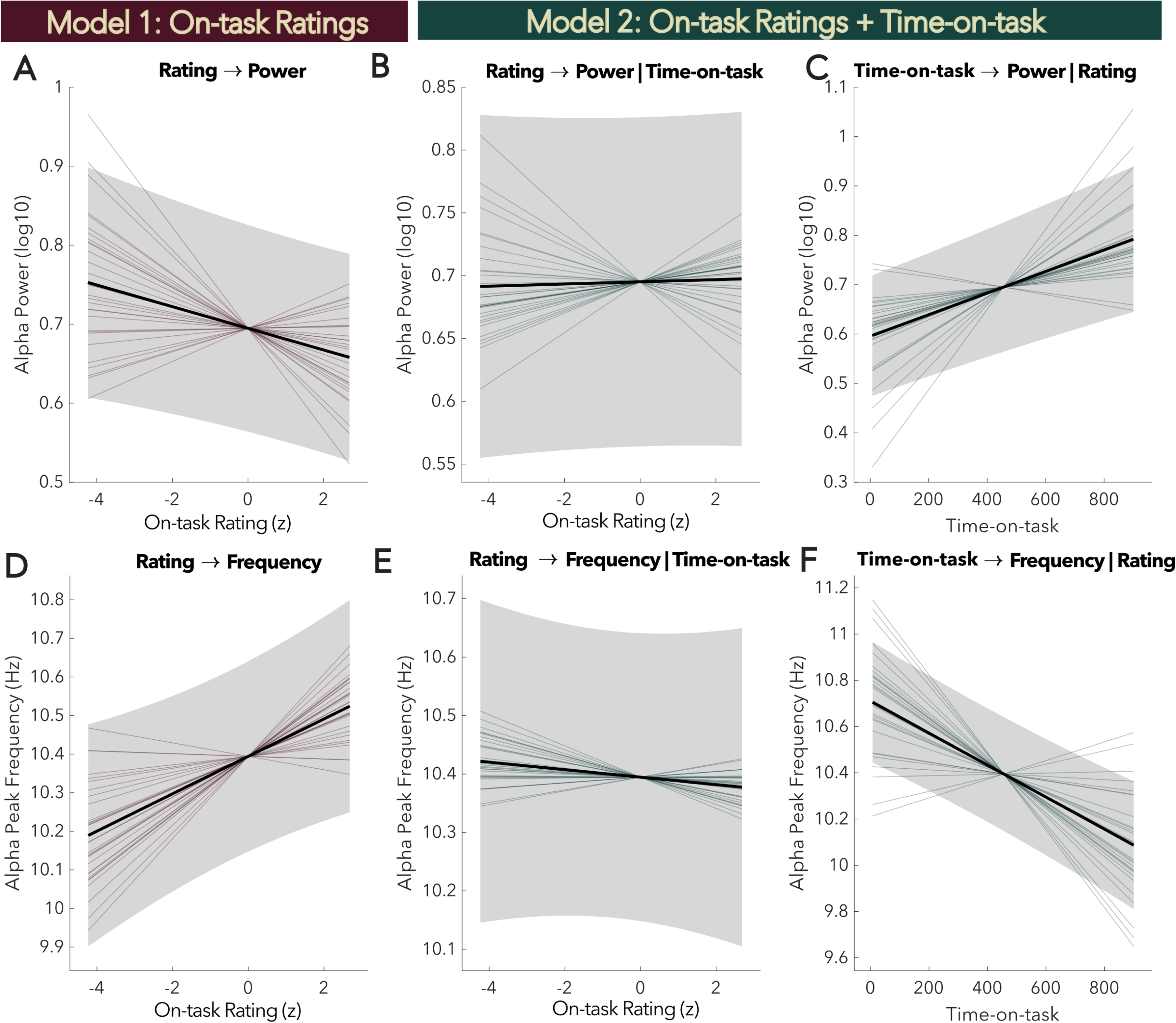
Mind-wandering-alpha relationships. Marginal effects from linear mixed-effects models relating pre-stimulus alpha activity to self-reported mind-wandering. Each panel shows per-participant fit lines (thin coloured lines; conditional predictions including participant-specific random intercepts and slopes), the population-level fixed-effect prediction (thick black line), and its 95% confidence interval (grey band). To emphasise variability in slopes rather than intercepts, individual lines are centred so that random-intercept offsets are removed and all lines pivot through the group mean. (A) Mind-wandering *→* alpha, estimated from a model with on-task rating as the sole fixed effect (random intercept and rating slope per participant). (B) The same mind-wandering *→* alpha relationship after controlling for trial (time-on-task), with time-on-task held at its mean. (C) The time-on-task *→* alpha relationship, controlling for on-task rating (on-task rating held at its mean). Models were fit by maximum likelihood; a likelihood-ratio test confirmed that including time-on-task (as a fixed effect and a per-participant random slope) improved model fit. Comparing (A) and (B) indicates the extent to which the mind-wandering–alpha association is independent of time-on-task. D-F Results of identical models to A-C but for alpha peak frequency.

On-task attention ratings were positively associated with both decision accuracy (*b* = 0.261, *SE* = 0.051, *t*(2246) = 5.09, *p <* .001, 95% CI [0.161, 0.362]) and confidence (*b* = 0.320, *SE* = 0.047, *t*(2246) = 6.84, *p <* .001, 95% CI [0.228, 0.411]), and negatively associated with reaction times (*b* = *−*0.083, *SE* = 0.029, *t*(2246) = *−*2.85, *p* = .004, 95% CI [*−*0.140*, −*0.026]). This shows that, as expected, when participants reported being more focused on the task, they performed objectively better, responded more quickly and were more confident in their responses. Participants also reported less on-task attention as a function of time-on-task, with ratings systematically decreasing over the course of the experimental session (*b* = *−*0.001, *SE <* 0.001, *t*(2246) = *−*4.69, *p <* .001, 95% CI [*−*0.002*, −*0.001]; see also Supplementary Figure S1 for the group-average evolution of on-task ratings over time). Time-on-task had no effect on accuracy (*b* = 0.000091, *SE <* 0.001, *t*(2246) = 0.45, *p* = .656, 95% CI [*−*0.00031, 0.00049]) or confidence (*b* = 0.00034, *SE <* 0.001, *t*(2246) = 1.91, *p* = .056, 95% CI [*−*0.000009, 0.00070]) but was associated with a reduction in reaction times (*b* = *−*0.00074, *SE <* 0.001, *t*(2246) = *−*10.09, *p <* .001, 95% CI [*−*0.00089*, −*0.00060]).

### 3.2 Alpha power and frequency relate to inattention (mind-wandering) but both relationships are fully explained by time-on-task

Next, we examined whether fluctuations in self-reported mind-wandering were related to the power and/or peak frequency of EEG alpha oscillations, each quantified as an average over the five trials immediately preceding each probe. Alpha power was log_10_-transformed prior to analysis, whereas peak alpha frequency is reported in its raw units (Hz). For every measure we fit two linear mixed-effects models by maximum likelihood, both including by-participant random intercepts and random slopes for on-task ratings. The first model (*Model 1*) included ratings as the sole fixed-effect predictor; the second (*Model 2*) added trial number to control for time-on-task effects across the session. Fixed effects were evaluated with *t*-tests, and the two nested models were compared with likelihood-ratio tests (LRTs). Analyses were based on 31 participants and 2,249 probe trials.

In the model without time-on-task, higher on-task ratings were associated with *lower* alpha power, *b* = *−*0.014, 95% CI [*−*0.026*, −*0.002], *t*(2247) = *−*2.25, *p* = .025 (Table 1). A second model including time-on-task as an additional predictor showed that time-on-task was a significant positive predictor of alpha power, *b* = 2.19 *×* 10*^−^*^4^, *t*(2246) = 5.57, *p <* .001, whereas the Similar to alpha power above, we fit models with and without time-on-task to predict peak frequency averaged across the five trials preceding each probe.

**Table 1.**
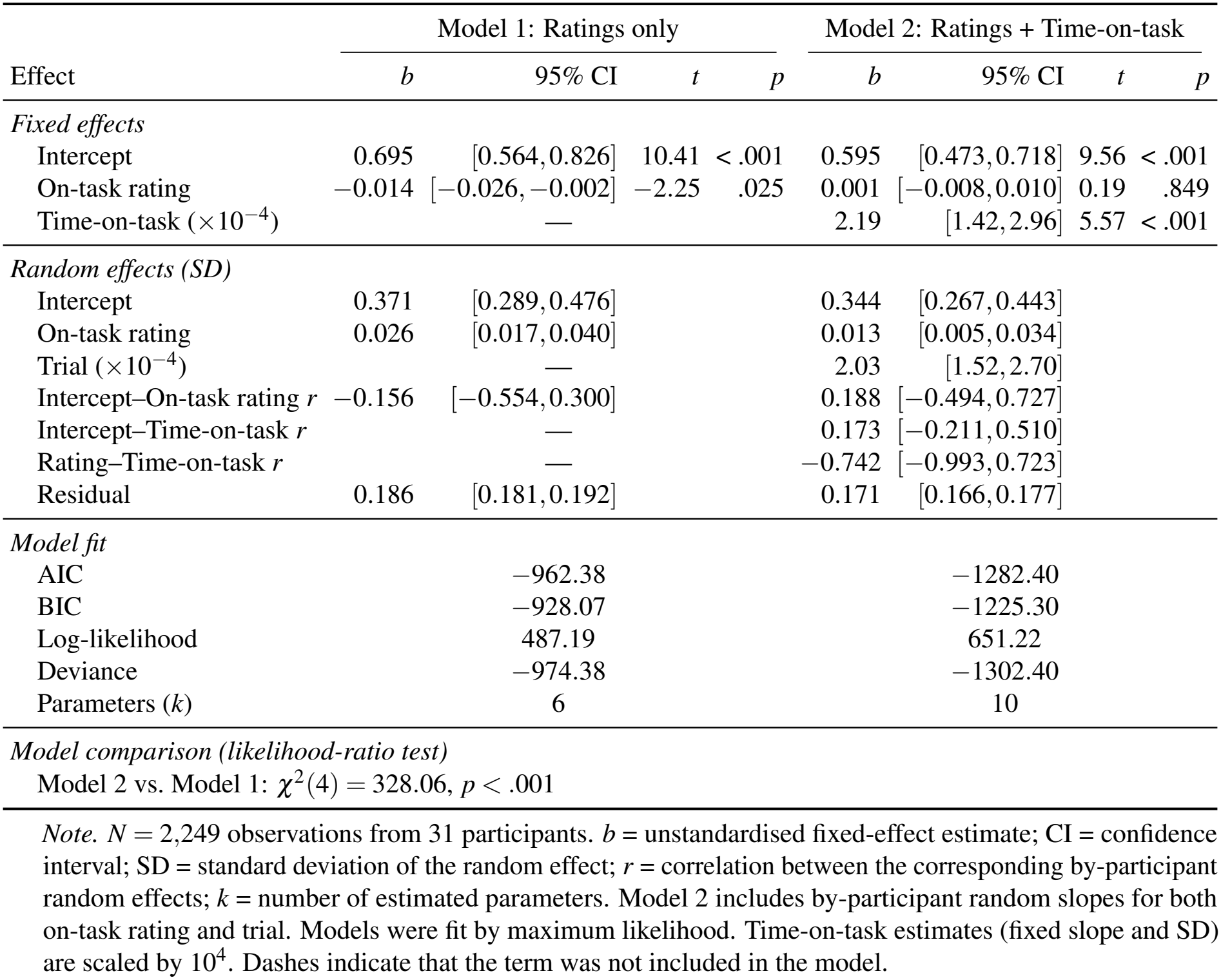
Linear mixed-effects models predicting log_10_ alpha power averaged over the five trials preceding on-task ratings.

|  | Model 1: Ratings only |  |  |  | Model 2: Ratings + Time-on-task |  |  |  |
| Effect | *b* | 95% CI | *t* | *p* | *b* | 95% CI | *t* | *p* |
|---|---|---|---|---|---|---|---|---|
| *Fixed effects* |  |  |  |  |  |  |  |  |
| Intercept | 0.695 | [0.564,0.826] | 10.41 | < .001 | 0.595 | [0.473,0.718] | 9.56 | < .001 |
| On-task rating | −0.014 | [−0.026,−0.002] | −2.25 | .025 | 0.001 | [−0.008,0.010] | 0.19 | .849 |
| Time-on-task (×10<sup>−4</sup>) | — |  |  |  | 2.19 | [1.42,2.96] | 5.57 | < .001 |
| *Random effects (SD)* |  |  |  |  |  |  |  |  |
| Intercept | 0.371 | [0.289,0.476] |  |  | 0.344 | [0.267,0.443] |  |  |
| On-task rating | 0.026 | [0.017,0.040] |  |  | 0.013 | [0.005,0.034] |  |  |
| Trial (×10<sup>−4</sup>) | — |  |  |  | 2.03 | [1.52,2.70] |  |  |
| Intercept–On-task rating *r* | −0.156 | [−0.554,0.300] |  |  | 0.188 | [−0.494,0.727] |  |  |
| Intercept–Time-on-task *r* | — |  |  |  | 0.173 | [−0.211,0.510] |  |  |
| Rating–Time-on-task *r* | — |  |  |  | −0.742 | [−0.993,0.723] |  |  |
| Residual | 0.186 | [0.181,0.192] |  |  | 0.171 | [0.166,0.177] |  |  |
| *Model fit* |  |  |  |  |  |  |  |  |
| AIC | −962.38 |  |  |  | −1282.40 |  |  |  |
| BIC | −928.07 |  |  |  | −1225.30 |  |  |  |
| Log-likelihood | 487.19 |  |  |  | 651.22 |  |  |  |
| Deviance | −974.38 |  |  |  | −1302.40 |  |  |  |
| Parameters (*k*) | 6 |  |  |  | 10 |  |  |  |
| *Model comparison (likelihood-ratio test)* |  |  |  |  |  |  |  |  |
| Model 2 vs. Model 1: *χ*<sup>2</sup>(4) = 328.06, *p* < .001 |  |  |  |  |  |  |  |  |

*Note.* *N* = 2,249 observations from 31 participants. *b* = unstandardised fixed-effect estimate; CI = confidence interval; SD = standard deviation of the random effect; *r* = correlation between the corresponding by-participant random effects; *k* = number of estimated parameters. Model 2 includes by-participant random slopes for both on-task rating and trial. Models were fit by maximum likelihood. Time-on-task estimates (fixed slope and SD) are scaled by 10<sup>4</sup>. Dashes indicate that the term was not included in the model.

In the baseline model (without time-on-task), higher on-task ratings were associated with higher pre-probe peak frequency, *b* = 0.048 Hz, 95% CI [0.009, 0.088], *t*(2247) = 2.41, *p* = .016 (Table 2). However, this effect did not survive the inclusion of time-on-task. In the second model, time-on-task was a strong negative predictor of peak frequency, *b* = *−*6.92 *×* 10*^−^*^4^ Hz/trial, *t*(2246) = *−*5.62, *p <* .001, reflecting a robust decline in pre-probe peak frequency across the session, whereas on-task ratings were no longer associated with peak frequency, *b* = *−*0.006 Hz, *t*(2246) = *−*0.35, *p* = .723. This indicates that the effect observed in the baseline model was likely driven by the shared temporal drift of both variables across the session rather than a genuine moment-to-moment relationship between on-task state and pre-probe peak frequency. Additionally, the second model (with time-on-task included) showed a significantly better fit, *χ*^2^(4) = 141.23, *p <* .001, than the baseline model.

**Table 2.** Linear mixed-effects models predicting alpha peak frequency (Hz) averaged over the five preceding trials from on-task rating.

|  | Model 1: Ratings only |  |  |  | Model 2: Ratings + Time-on-task |  |  |  |
| Effect | *b* | 95% CI | *t* | *p* | *b* | 95% CI | *t* | *p* |
|---|---|---|---|---|---|---|---|---|
| *Fixed effects* |  |  |  |  |  |  |  |  |
| Intercept | 10.394 | [10.148, 10.641] | 82.61 | < .001 | 10.710 | [10.448, 10.972] | 80.27 | < .001 |
| On-task rating | 0.048 | [0.009, 0.088] | 2.41 | .016 | −0.006 | [−0.042, 0.029] | −0.35 | .723 |
| Time-on-task (×10<sup>−4</sup>) | — |  |  |  | −6.92 | [−9.34, −4.51] | −5.62 | < .001 |
| *Random effects (SD)* |  |  |  |  |  |  |  |  |
| Intercept | 0.694 | [0.539, 0.894] |  |  | 0.718 | [0.551, 0.935] |  |  |
| On-task rating | 0.057 | [0.022, 0.148] |  |  | 0.010 | [0.000, 0.413] |  |  |
| Trial (×10<sup>−4</sup>) | — |  |  |  | 5.77 | [3.98, 8.36] |  |  |
| Intercept–On-task rating *r* | 0.142 | [−0.507, 0.688] |  |  | 0.870 | [0.839, 0.895] |  |  |
| Intercept–Time-on-task *r* | — |  |  |  | −0.274 | [−0.584, 0.105] |  |  |
| Rating–Time-on-task *r* | — |  |  |  | 0.236 | [−0.145, 0.555] |  |  |
| Residual | 0.811 | [0.787, 0.835] |  |  | 0.780 | [0.757, 0.803] |  |  |
| *Model fit* |  |  |  |  |  |  |  |  |
| AIC | 5583.1 |  |  |  | 5449.9 |  |  |  |
| BIC | 5617.4 |  |  |  | 5507.1 |  |  |  |
| Log-likelihood | −2785.60 |  |  |  | −2714.90 |  |  |  |
| Deviance | 5571.1 |  |  |  | 5429.9 |  |  |  |
| Parameters (*k*) | 6 |  |  |  | 10 |  |  |  |
| *Model comparison (likelihood-ratio test)* |  |  |  |  |  |  |  |  |
| Model 2 vs. Model 1: *χ*<sup>2</sup>(4) = 141.23, *p* < .001 |  |  |  |  |  |  |  |  |

*Note.* *N* = 2,249 observations from 31 participants. *b* = unstandardised fixed-effect estimate; CI = confidence interval; SD = standard deviation of the random effect; *r* = correlation between the corresponding by-participant random effects; *k* = number of estimated parameters. Model 2 includes by-participant random slopes for both on-task rating and time-on-task. Models were fit by maximum likelihood. Time-on-task estimates (fixed slope and SD) are scaled by 10<sup>4</sup>. Dashes indicate that the term was not included in the model.

**Table 3.** Behaviour-control mixed-effects models predicting preceding-window EEG from on-task rating and behavioural covariates.

|  | Alpha power (log<sub>10</sub>) |  | APF (Hz) |  |
| Predictor | No time-on-task | + Time-on-task | No time-on-task | + Time-on-task |
|---|---|---|---|---|
| *Fixed effects: b (SE)* |  |  |  |  |
| Intercept | 0.688<sup>***</sup> (0.067) | 0.589<sup>***</sup> (0.068) | 10.388<sup>***</sup> (0.133) | 10.697<sup>***</sup> (0.136) |
| Attention rating | **–0.015<sup>\*\*\*</sup> (0.004)** | 0.001 (0.004) | **0.052<sup>\*\*</sup> (0.017)** | 0.002 (0.018) |
| RT (*z*) | −0.006 (0.005) | 0.008 (0.005) | 0.041<sup>*</sup> (0.021) | −0.003 (0.021) |
| Confidence | 0.021<sup>*</sup> (0.011) | **0.025<sup>\*</sup> (0.010)** | −0.069 (0.046) | −0.082 (0.045) |
| Accuracy | −0.022<sup>*</sup> (0.011) | −0.020 (0.010) | 0.030 (0.046) | 0.024 (0.045) |
| Contrast | 0.046 (0.045) | 0.022 (0.043) | 0.123 (0.195) | 0.198 (0.191) |
| Time-on-task (×10<sup>−4</sup>) | — | **2.20<sup>\*\*\*</sup> (0.16)** | — | **–6.91<sup>\*\*\*</sup> (0.69)** |
| *Model fit* |  |  |  |  |
| AIC | −954.96 | −1142.60 | 5581.0 | 5484.8 |
| BIC | −909.21 | −1091.10 | 5626.8 | 5536.3 |
| Log-likelihood | 485.48 | 580.29 | −2782.50 | −2733.40 |
| Deviance | −970.96 | −1160.60 | 5565.0 | 5466.8 |
| Parameters (*k*) | 8 | 9 | 8 | 9 |
| LRT vs. no time-on-task, *χ*<sup>2</sup>(1) | — | 189.63<sup>***</sup> | — | 98.20<sup>***</sup> |

*Note.* *N* = 2,249 observations from 31 participants. Cells show the unstandardised fixed-effect estimate *b* with its standard error in parentheses. All models included a by-participant random intercept (1 \| participant); random effects are omitted from the table. Models were fit by maximum likelihood. Time-on-task estimates (and SE) are scaled by 10<sup>4</sup>. Dashes indicate that the term was not included in the model. For each model we also applied the False Discovery Rate (FDR) (Benjamini and Hochberg, 1995) correction to the p-values of fixed effect predictors. The predictors whose p-values were significant after FDR correction are highlighted in bold.
<sup>\*</sup> *p* < .05; <sup>\*\*</sup> *p* < .01; <sup>\*\*\*</sup> *p* < .001 uncorrected.

Given that attention ratings were significantly associated with behavioural measures (accuracy, confidence, RTs, see Figure 2), it is possible that these measures might also fluctuate with alpha activity across the experimental session. Hence, to test whether alpha activity fluctuated with both subjective and objective task measures, we also fit control models with RT, accuracy, confidence, and contrast as additional covariates. With all four behavioural covariates controlled for, attention ratings remained reliably associated with pre-probe alpha power, *b* = *−*0.015, 95% CI [*−*0.023*, −*0.007], *t*(2243) = *−*3.65, *p <* .001, and peak alpha frequency, *b* = 0.052 Hz, 95% CI [0.018, 0.086], *t*(2243) = 2.99, *p* = .003. As in the main analysis, however, both relationships were fully explained by time-on-task: once trial order was added to the models, attention ratings were no longer significant (alpha power: *b* = 0.001, *p* = .738; APF: *b* = 0.002, *p* = .929), whereas time-on-task itself was a strong predictor (both *p*s *<* .001), and the time-on-task models fit substantially better (alpha: *χ*^2^(1) = 189.63; APF: *χ*^2^(1) = 98.20; both *p*s *<* .001). Additionally, decision confidence was significantly related to alpha power, even after controlling for time-on-task, *b* = 0.025, 95% CI [0.005, 0.045], *SE* = 0.010, *t*(2242) = 2.44, *p* = .015 (*p_FDR_* = .045). Although both confidence and accuracy fixed effect terms were significant in the no time-on-task model, these effects did not survive a multiple comparison correction (FDR: Benjamini and Hochberg, 1995). Similarly, the fixed effect of RT on alpha peak frequency was significant in the no time-on-task model but did not survive the FDR correction.

#### 3.2.1 Relationships between EEG power and mind-wandering reports across frequency-electrode space

We also conducted an exploratory analysis to test whether there were any relationships between EEG power and on-task ratings outside the pre-defined alpha frequency range. We used mass-univariate mixed effect models and cluster-based permutation testing across all electrodes and frequencies (1-30Hz). Similar to the alpha range analyses, we computed two models: one predicting power from on-task ratings and behaviour only, and one with time-on-task (trial order) included as well. In the model without time-on-task, we found a significant negative cluster, cluster_stat_ = *−*671.78*, p <* .001 spanning 1–14 Hz and spread over all electrodes (see Figure 4). However, as in the alpha analyses above, once time-on-task was included, no significant clusters showing a similar link between spectral power and on-task ratings were found. This pattern of results suggests that the effect was driven by shared time-on-task trends in attention ratings and EEG power rather than moment-to-moment co-fluctuations between the two.

**Figure 4.**
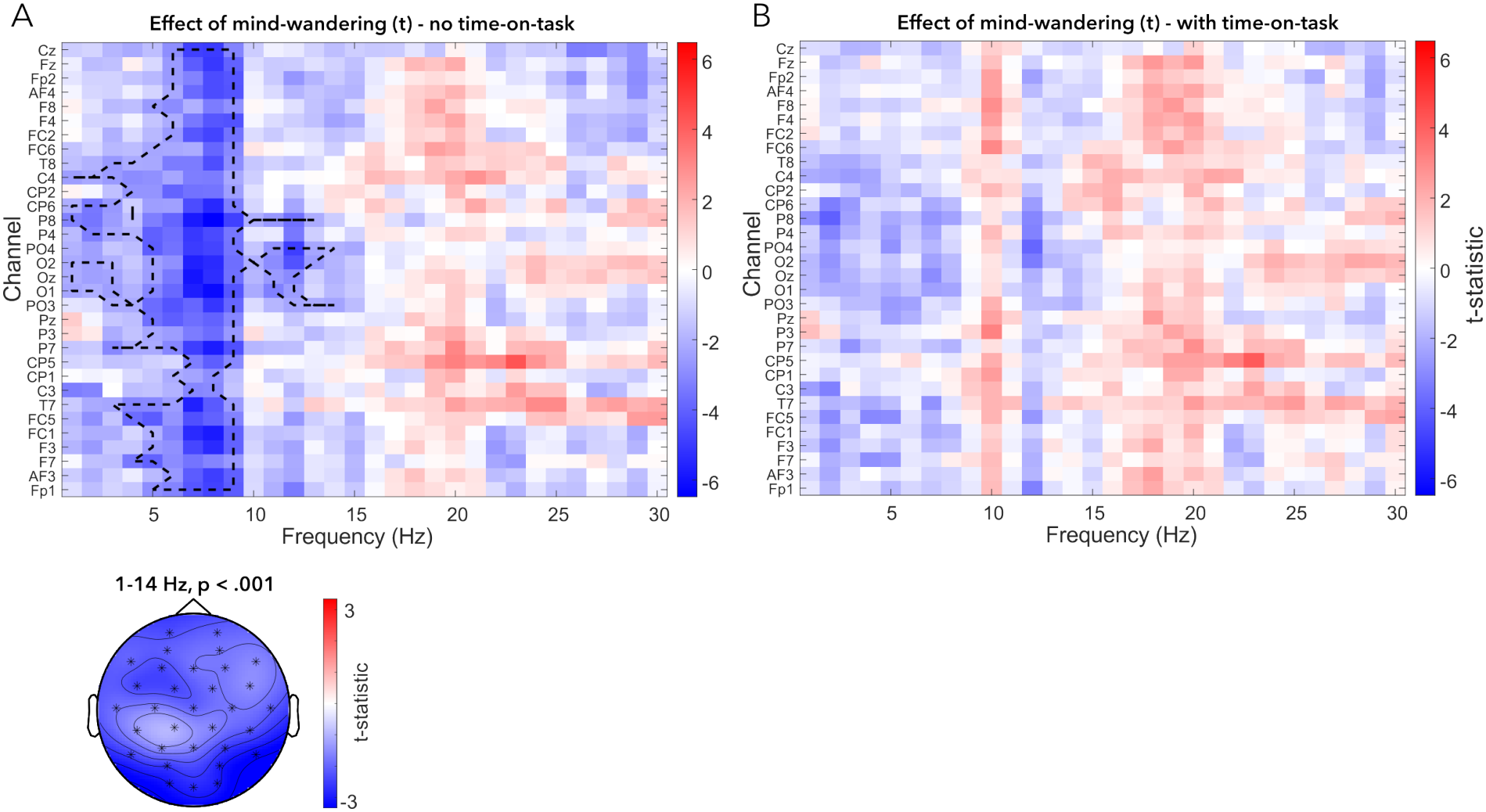
Relationships between spectral power and mind-wandering reports across electrodes and frequencies. The frequency-electrode plots show the group-mean t-values from mixed effect regression models at each electrode and frequency point for the relationship between on-task ratings (z-scored) and EEG power (log). (A) The relationship between on-task ratings and spectral power was estimated in a model that additionally controlled for any effects of behaviour (accuracy, confidence, RT, and stimulus contrast) on EEG power. (B) The relationship between on-task ratings and spectral power was estimated in a model that controlled for all behaviour plus time-on-task. Significant clusters (at p < .05) are highlighted with a dashed black line. The topography shows the spatial distribution of the cluster effect. It plots the average t-values for the significant cluster across all significant frequencies (1-14 Hz). Significant electrodes are highlighted with a black asterisk.

### 3.3 Time-on-task has not been adequately controlled for in previous studies linking alpha activity and mind-wandering

We conducted a systematic review of the literature of studies investigating the relationship between alpha power and mind-wandering reports in neurotypical adults. In total, N = 25 relevant studies were reviewed. 24 studies used a probe-caught mind-wandering measure, whereas one (Shinagawa et al., 2025) used a self-caught mind-wandering measure. All studies used eyes-open paradigms. 18 out of the 25 studies reported a positive relationship between alpha power and mind-wandering, i.e., increased alpha power correlated with less on-task attention. Operationalised in the terms of the present study, this is consistent with the negative alpha power – on-task rating relationship we found, where higher alpha power was associated with less subjective on-task attention, or more mind-wandering. Four studies reported null effects and three reported the opposite effects, i.e., higher alpha power indicating fewer reports of mind-wandering.

The main aim of this review was to determine whether the effects of time-on-task had been accounted for in the analyses of previous studies. We found that almost none of the studies explicitly reported controlling for time-on-task effects on the alpha power – mind-wandering relationship in their analyses. Six out of the 25 studies reported testing for time-on-task trends in their mind-wandering measure, with five reporting that mind-wandering increased across the experiment. This is consistent with the present findings showing a linear decrease in on-task ratings across the experiment. Of these, Arnau et al. (2020) additionally reported a significant time-on-task trend in their alpha power measure, but without testing whether/how the EEG and behavioural time-on-task effects related to each other. Macdonald et al. (2011) reported that alpha–attention correlations peaked at a *∼*7-min smoothing window and then returned to baseline at longer windows, rather than continuing to strengthen as would be expected if the relationship were entirely driven by time-on-task. This may indicate that the relationship they found reflects genuine attentional-state fluctuations on a multi-minute timescale rather than a monotonic experiment-long time-on-task trend, which would predict continuously-increasing correlations with wider windows. Gouraud et al. (2021) additionally reported analyses that provided indirect evidence against time-on-task potentially confounding their observed alpha power – mind-wandering relationships. They found evidence of non-monotonic changes in mind-wandering reports across experimental blocks only. They argued that this non-linear effect made it less likely that time-on-task drifts were responsible for the linear relationship between alpha and mind-wandering they found. However, the vast majority of studies did not account for the effects of time-on-task, either directly or indirectly, in their analyses.

### 3.4 Aperiodic parameters link to subjective attention independently of time-on-task

Recent studies have linked aperiodic EEG activity to cognitive functions, including attention (Waschke et al., 2021), but it remains unknown whether aperiodic activity contributes to previously observed relationships between EEG and mind-wandering. Therefore, we also tested whether the offset and exponent parameters of the aperiodic EEG component related to on-task ratings after time-on-task trends and behaviour were controlled for. A mass-univariate mixed-effects model, predicting offset/exponent with fixed effects of on-task ratings, trial order, behavioural measures, and a random effect of participant intercept, was fit at each electrode. Cluster-based permutation testing (shuffling on-task ratings within participants) was used to correct for multiple comparisons across electrodes. For aperiodic offset, lower pre-probe offset values were linked to higher on-task ratings (cluster_stat_ = *−*44.02*, p <* .001). Similarly, lower pre-probe exponents were also linked to higher on-task ratings (cluster_stat_ = *−*39.10*, p* = .001). These relationships were independent of all other behavioural measures, with no significant clusters found for accuracy, confidence, RT, or stimulus contrast. Importantly, the links between both aperiodic parameters and on-task ratings were independent of time-on-task, despite time-on-task being a significant positive predictor of both offset (cluster_stat_ = 42.96*, p <* .001) and exponent (cluster_stat_ = 9.85*, p* = .020). Figure 5 A-B shows the topographical distributions of the effects

**Figure 5.**
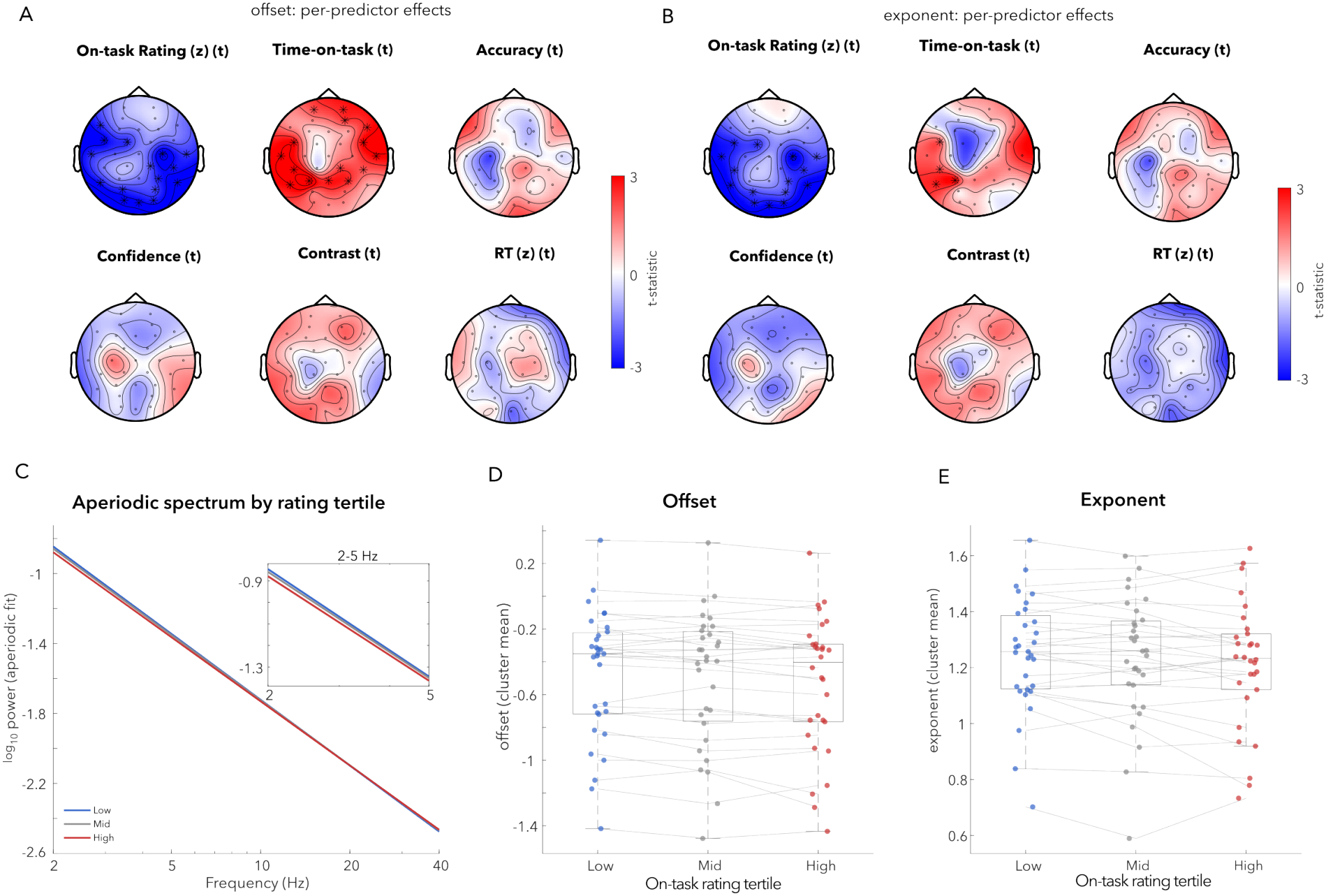
Relationships between aperiodic EEG parameters and mind-wandering. A-B plot topographies showing the effects (t-values) of each predictor: on-task ratings, trial order (time-on-task), accuracy, confidence, contrast, and RT on offset and exponent respectively. Significant electrodes are highlighted with a black asterisk (*). A For offset, the mind-wandering effect was significant at 16 electrodes and the time-on-task effect was significant at 15 electrodes. B For exponent, the mind-wandering effect was significant at 15 electrodes and the time-on-task effect was significant at 4. No other significant clusters were found. C plots the group-mean aperiodic power spectrum in log-log scale for tertiles of on-task ratings: low, medium, and high. The spectrum is averaged across the 15 significant electrodes included in the exponent cluster. The inset in the upper right corner zooms in on the 2-5Hz portion of the spectrum. D-E plot per-participant mean offset and exponent values for low, medium, and high tertiles of on-task ratings (coloured dots). The means are computed across the electrodes included in the significant clusters only. The central boxplot lines correspond to the median, the upper box edges correspond to the 0.75 quantile and the lower edges represent the 0.25 quantile. The whiskers represent the non-outlier maximum and minimum values. Grey lines connect the per-participant mean values between the three tertiles of on-task ratings. Tertiles in C, D, and E are used for illustrative purposes only and are not part of the statistical analysis.

## 4 Discussion

We examined the relationships between subjective reports of on-/off-task attention (i.e., mind-wandering) and both periodic and aperiodic EEG features. We found that higher subjective on-task focus was associated with lower alpha power and higher peak alpha frequency. A frequency-resolved analysis (1-30Hz) confirmed the strongest negative relationship between EEG power and on-task attention in the lower alpha band, and including the upper theta band. However, on-task attention ratings systematically decreased with time-on-task, and alpha power and frequency systematically increased/decreased, respectively. When time-on-task was controlled for in the analyses, the relationships between mind-wandering and both alpha power and frequency were no longer statistically significant. A systematic review of previous studies reporting relationships between alpha power and measures of mind-wandering found that almost none had explicitly controlled for time-on-task in their analyses. Both the aperiodic offset and exponent correlated with fluctuations in mind-wandering independently of time-on-task, and may therefore provide a more direct marker of fluctuations in subjective appraisals of attention or mind-wandering.

### 4.1 Oscillatory EEG measures track subjective on-task attention through shared temporal drift

Higher on-task ratings were associated with faster responses, higher accuracy, and greater confidence in our letter-number decision-making task, indicating that off-task ‘mind-wandering’ states led to suboptimal objective behavioural performance (Jin et al., 2019; Pepin et al., 2021; Qin et al., 2011). On-task ratings also decreased systematically with time-on-task, in line with linear increases in mind-wandering reports found in previous studies (Arnau et al., 2020; Compton et al., 2024; Conrad and Newman, 2021; Macdonald et al., 2011; Wamsley and Summer, 2020). Interestingly, accuracy and confidence remained stable with time-on-task, and reaction times shortened. Hence, the increase in mind-wandering with time-on-task may have represented increased task automation as a result of extended practice, rather than full disengagement from the task as a result of boredom or fatigue (Baird et al., 2012).

Our finding of increased alpha power with decreased on-task attention (before controlling for time-on-task) is in line with previous studies that reported a positive relationship between alpha power and mind-wandering (18 of 25 studies in the systematic review: e.g., Arnau et al., 2020; Macdonald et al., 2011; Groot et al., 2021, see Table 4). However, the vast majority of these studies did not directly report controlling for time-on-task in their analyses or experimental designs, despite five studies reporting systematic increases in mind-wandering reports with time-on-task. Taken together, this omission in previous studies, combined with our finding that time-on-task fully accounted for the apparent relationship between alpha power and on-task ratings, emphasises the need for future studies to control for time-on-task before inferring a direct link between alpha activity and mind-wandering.

**Table 4.** Summary of reviewed studies on the relationship between alpha-band power and mind-wandering, and whether the analysis controlled for a time-on-task trend.

| **Reference** | **Alpha – on-task at-tention relationship** | **Time-on-task trend control** | **Time-on-task trend in mind-wandering** |
|---|---|---|---|
| Arnau et al., 2020 | Negative | No | Yes |
| Baird et al., 2014 | Positive | No | Not reported |
| Baldwin et al., 2017 | Negative | No | Not reported |
| Broadway et al., 2015 | Null | No | Not reported |
| Compton et al., 2019 | Negative | No | Not reported |
| Compton et al., 2024 | Negative | No | Yes |
| Conrad and Newman, 2021 | Negative | No | Yes |
| Dhindsa et al., 2019 | Null | No | Not reported |
| Dias da Silva et al., 2022 | Negative | No | Not reported |
| Esposito et al., 2022 | Negative | No | Not reported |
| Gouraud et al., 2021 | Negative | No* | Yes* |
| Groot et al., 2021 | Negative | No | Not reported |
| Ibáñez-Molina and Iglesias-Parro, 2014 | Null | Not reported* | Not reported |
| Jin et al., 2019 | Negative | No | Not reported |
| J. W. Y. Kam et al., 2021 | Negative | No | Not reported |
| J. W. Kam et al., 2025 | Negative | No | Not reported |
| Kirschner et al., 2012 | Negative | No | Not reported |
| Macdonald et al., 2011 | Negative | Yes | Yes |
| Polychroni et al., 2022 | Negative | No | Not reported |
| Prieto et al., 2021 | Positive | No | Not reported |
| Qin et al., 2011 | Null | No | Not reported |
| Shinagawa et al., 2025 | Positive | No | Not reported |
| Thielking et al., 2026 | Negative | No | Not reported |
| Wamsley and Summer, 2020 | Negative | No | Yes |
| Yang et al., 2022 | Negative | No | Not reported |

*Note.* \* Although Gouraud et al., 2021 did not statistically control for time-on-task trends they reported that mind-wandering reports changed across the experimental blocks in a non-monotonic way, making a linear time-on-task confound unlikely. Ibáñez-Molina and Iglesias-Parro, 2014 only briefly reported a null relationship between alpha power and mind-wandering without further detail regarding the statistical methods used in making these inferences.

An analysis conducted across the EEG power spectrum (1-30 Hz) showed that the relationship between EEG power and subjective on-task ratings was strongest in the lower alpha band but also included the upper theta range (see Figure 4). Theta power has previously been linked to mind-wandering (Braboszcz and Delorme, 2011; J. W. Y. Kam et al., 2022), especially in studies using a theta/beta ratio as an index of mind-wandering reports (van Son, De Blasio, et al., 2019; van Son, de Rover, et al., 2019), and time-on-task effects are not limited to the alpha band (Arnau et al., 2020; Kopčanová et al., 2025). For example, Arnau et al. (2020) found that inter-trial theta power increased with time-on-task which they attributed to increased idling of cognitive control networks. In an earlier study, we also showed increases in power across the theta, alpha, and beta range (Kopčanová et al., 2025). Importantly, here, the relationship between upper theta-band power and on-task ratings disappeared after controlling for time-on-task, which was not accounted for in previous studies.

In addition to alpha power, we also found a novel positive relationship between on-task attention and alpha peak frequency. However, this relationship also became non-significant when we controlled for time-on-task. We previously found that both pre– and post-stimulus alpha frequency estimates systematically decreased with time-on-task in the present dataset (Kopčanová et al., 2025). An earlier study testing the relationship between alpha frequency and mind-wandering showed that alpha peak frequency (measured at post-stimulus time-points) was higher in on-task than in off-task states (Hua et al., 2022). This pattern matches the present findings, at least when not accounting for time-on-task trends. The current results raise the question of whether, similar to alpha power, the relationship between alpha peak frequency and mind-wandering may generally be explained by time-on-task.

### 4.2 Confound or mechanism?

Our results call into question the functional relevance of the alpha–mind-wandering relationship, although they do not rule out a functional relationship entirely. Plausible functional interpretations remain that could explain the pattern of our results. Alpha activity has been associated with cortical excitability and/or arousal levels (Iemi et al., 2022; Romei et al., 2008; Dahl et al., 2022; Kosciessa et al., 2021), making it a reasonable candidate correlate of mind-wandering. Relatedly, alpha power has been shown to mediate the relationship between arousal, as indexed with pupillometry, and on-task reports (Whitmarsh et al., 2021), though this analysis did not account for time-on-task effects. However, the present results suggest that the relationship between alpha activity and mind-wandering is either spuriously driven by shared temporal trends, or that these shared trends occur as a result of a common underlying cause driving both processes.

Time-on-task is fixed by the experimental design, it can therefore only act as a cause on EEG and behaviour. Adjusting for it should amount to removing a common confound from the data. However, slowly fluctuating latent states such as arousal, engagement, fatigue or learning are also likely to be approximated by time-on-task. In this scenario, if alpha and mind-wandering were both driven by a common slowly fluctuating state, then the association between them could represent a genuine brain-behaviour relationship that happens to be organised on the timescale of a typical experimental session, and controlling for elapsed time would remove the mechanism along with the confound. An example common cause may be changes in the effort exerted to complete a task. With practice, task performance may become more automatic and the effort required to perform the task may reduce, as evidenced here by significantly shorter response times over time, thus allowing for more task disengagement and off-task mind-wandering. Therefore, we cannot exclude the possibility that the shared temporal trend has functional significance. The design of our study, and previous correlational studies analysing trial-by-trial or probe-by-probe relationships across an experimental session (e.g., Arnau et al., 2020; Groot et al., 2021; Thielking et al., 2026), does not allow for adjudication between these explanations. One way to dissociate components of what we call the time-on-task effect could be an interventional study that manipulates alpha activity, potentially using brain stimulation or neurofeedback. Another may be controlling and titrating task difficulty dynamically in order to manipulate the effort invested in the task.

### 4.3 Aperiodic activity tracks subjective on-task attention independently of time-on-task

In contrast to the findings on rhythmic activity, here, aperiodic EEG activity was directly linked to subjective on-task attention reports. We found that higher on-task attention was associated with lower aperiodic offset and exponent (i.e., flatter spectra), independently of time-on-task. This effect was also independent of the other behavioural measures (accuracy, confidence, RTs). Functionally, the aperiodic exponent and offset have been proposed to reflect the balance of underlying synaptic currents, with lower values corresponding to a hyperexcitable (E > I) state and higher values to a hypoexcitable (E < I) state (Gao et al., 2017; Martínez-Cañada et al., 2023; Brake et al., 2024; Donoghue, 2025; Preston et al., 2026). The aperiodic exponent tracks the transition from wakefulness to sleep and varies with arousal state (Lendner et al., 2020). A shift to lower arousal would predict steeper spectra in hypoexcitable off-task states, in line with our findings. The offset has been linked to the rate of neural spiking (Manning et al., 2009; Miller et al., 2012), which underlies cognitive functions (Voytek and Knight, 2015). Here, the link between offset and on-task attention may indicate fluctuations in the cognitive effort exerted in the task.

Previous studies have also linked the aperiodic component to attentional processes. For example, Waschke et al. (2021) showed evidence that selectively allocating attention produces a modality-specific flattening of EEG spectra. J. W. Y. Kam et al. (2026) found significant differences in the aperiodic component between internal and external attentional states in a blocked design. They found lower offsets and flatter slopes during internal orienting of attention typically associated with mind-wandering, contrasting the present results that associate lower offset and exponent with higher on-task attention. The differences in the direction of the effects may be due to study design, task modality, or time-scales of aperiodic component estimation. For instance, we estimated the aperiodic activity from trial-level data preceding attentional probes, whereas J. W. Y. Kam et al. (2026) estimated theirs from task blocks designed to manipulate the orienting of attention.

Considering the overall pattern of our periodic and aperiodic findings, a common excitability-based account may explain the results. The oscillatory and aperiodic measures diverge in the timescale at which they index subjective on-task ratings. Once time-on-task was controlled, no co-variability between alpha activity and subjective on-task ratings remained, whereas the aperiodic relationship persisted. However, the direction of the alpha effect prior to time-on-task control, and the direction of the aperiodic effect, both point to underlying changes in cortical excitability. Increases in alpha power, as well as increases in the aperiodic offset and exponent, indicate decreased cortical excitability that may be linked to lower task engagement and lower attention ratings, in line with the effects we found. This may suggest subjective judgments of attentional focus or “on-taskness” are underpinned by a shared excitability/arousal state that has both a slow, session-scale component indexed only by alpha activity, and a faster, trial-timescale component, only indexed by aperiodic activity.

Nevertheless, the E/I account of aperiodic activity, while the most common interpretation, rests largely on indirect evidence from computational models (Gao et al., 2017; Lendner et al., 2020; Waschke et al., 2021). Direct physiological manipulations support it only partially (Donoghue, 2025; Salvatore et al., 2024; Preston et al., 2026). Aperiodic activity is a global measure that may be shaped by other factors such as changes in the correlation structure of neural firing (Voytek and Knight, 2015) or oscillation damping (Evertz et al., 2022). The exact nature of the underlying physiology that gives rise to the aperiodic component and the basis for its relationship to subjective attention thus remain to be determined.

### 4.4 Implications for monitoring task performance

Our findings have practical implications for studies looking to design wearable attention tracking systems. Given that alpha power and frequency effects on subjective attention disappeared after controlling for time-on-task, they might not be appropriate targets for tracking attentional lapses. If simply tracking elapsed time can predict subjective attentional state better than an EEG measure that requires expensive equipment, then the EEG measure is not suitable as a predictor of attentional lapses in practice. Aperiodic parameters might provide better candidate markers of moment-to-moment changes in attentional state as they were independent of time-on-task trends. Furthermore, our results are in line with studies suggesting low pre-stimulus alpha power primarily influences subjective aspects of perception, such as confidence and perceptual awareness (Benwell et al., 2017; Benwell et al., 2022; Iemi et al., 2017; Iemi and Busch, 2018; Iemi et al., 2022; Samaha and Postle, 2017; Wöstmann et al., 2019), instead of influencing objective task performance. Interestingly, like alpha activity, aperiodic activity also predicted only subjective attention, and not objective behavioural measures. This dissociation of EEG effects from objective performance measures may limit the utility of these measures in detecting attentional lapses (such as those associated with mind-wandering). Real-world mind-wandering studies should take these caveats into account and consider time-on-task in their study designs and/or statistical models.

### 4.5 Factors influencing the effect of time-on-task

Here, we treat being on– or off-task as a single construct, measuring only the level of subjective on-task attention. However, mind-wandering studies often distinguish between different types of off-taskness, such as dissociating ‘mind-wandering’ from ‘mind-blanking’. Studies have shown that these may represent distinct states underpinned by distinct neural mechanisms (Munoz-Musat et al., 2025; Mortaheb et al., 2022). It remains possible that these different subjective attentional states underlie dissociable temporal trends.

Further, our results may not generalise to other mind-wandering study designs that use paradigms with an interoceptive focus or requiring their participants to close their eyes. For instance, J. W. Y. Kam et al. (2022) suggested that the direction of the attentional focus on the task, specifically internal (e.g., breathing task) vs external (e.g., visual task) orienting of attention, may influence how alpha activity relates to mind-wandering reports. Also, Thielking et al. (2026) recently showed that alpha effects on mind-wandering differ between eyes-open and eyes-closed conditions: during the eyes-closed condition higher alpha power predicted less mind-wandering. Therefore, it remains to be seen whether time-on-task is a factor to be considered in cases where relationships between alpha activity and mind-wandering differ from the positive link we observed here (prior to time-on-task control).

In our systematic review, we focused on eyes-open exteroceptive paradigms with probe-caught designs (where participants are prompted to report their attention), similar to ours. Only one of the 25 studies used a self-caught paradigm (Shinagawa et al., 2025). Hence, differences in probe design are unlikely to account for the lack of time-on-task independent relationships between oscillatory measures and subjective attention in the present study. However, so far, we have only investigated time-on-task effects during performance of visual tasks (Benwell et al., 2019; Kopčanová et al., 2025). Performing tasks in other modalities may give rise to different effects on EEG features, or mind-wandering. For instance, using an auditory metronome task, Perquin et al. (2026) did not find time-on-task effects in oscillatory MEG measures and identified time-independent positive associations between theta, alpha, and beta power and off-task ratings. Therefore, previously observed time-on-task trends may be modality-specific and investigating brain-behaviour relationships in other modalities may not require controlling for these. Of note, Macdonald et al. (2011), included in the systematic review, tested different time scales by integrating alpha power and mind-wandering reports over time windows of different lengths. A monotonic experiment-long time-on-task trend would predict continuously-increasing alpha–mind-wandering correlations with increasing window length. However, correlations peaked at a *∼*7-min integration window length, and then decreased again for longer windows, indicating that the relationship may also reflect genuine co-variability of alpha and mind-wandering on the scale of several minutes, coincidentally the length of typical experimental blocks. Hence, relationships between alpha power and mind-wandering may persist even after controlling for time-on-task, but on a shorter timescale than the one investigated here.

### 4.6 Conclusions

The current results highlight that drifts with time-on-task can generate potentially spurious brain–behaviour relationships in trial-by-trial designs across the full power spectrum. Therefore, time-on-task should be considered before attributing EEG band power effects to mental states and behaviour. Rather than capturing genuine moment-to-moment fluctuations in the subjective experience of being “on task”, alpha (and theta) band activity may correlate with mind-wandering reports simply because they both drift with time-on-task, or because both changes are driven by a common cause, which remains to be determined. In contrast, both the aperiodic offset and exponent correlated with fluctuations in mind-wandering even after controlling for time-on-task, suggesting a more direct link between E/I balance and the subjective experience of task focus. Taken together, these results suggest that aperiodic, and not periodic, activity may be a more direct neural indicator of being on-task or, conversely, engaging in mind-wandering – an important consideration in practical applications developing EEG-based task performance monitors.

## Acknowledgements

M.K. was funded by a Scottish Graduate School of Social Science (United Kingdom Research and Innovation Economic and Social Research Council: ES/P000681/1) studentship awarded to C.K., C.S.Y.B., and G.T.

## Supplementary material

**Figure S1.**
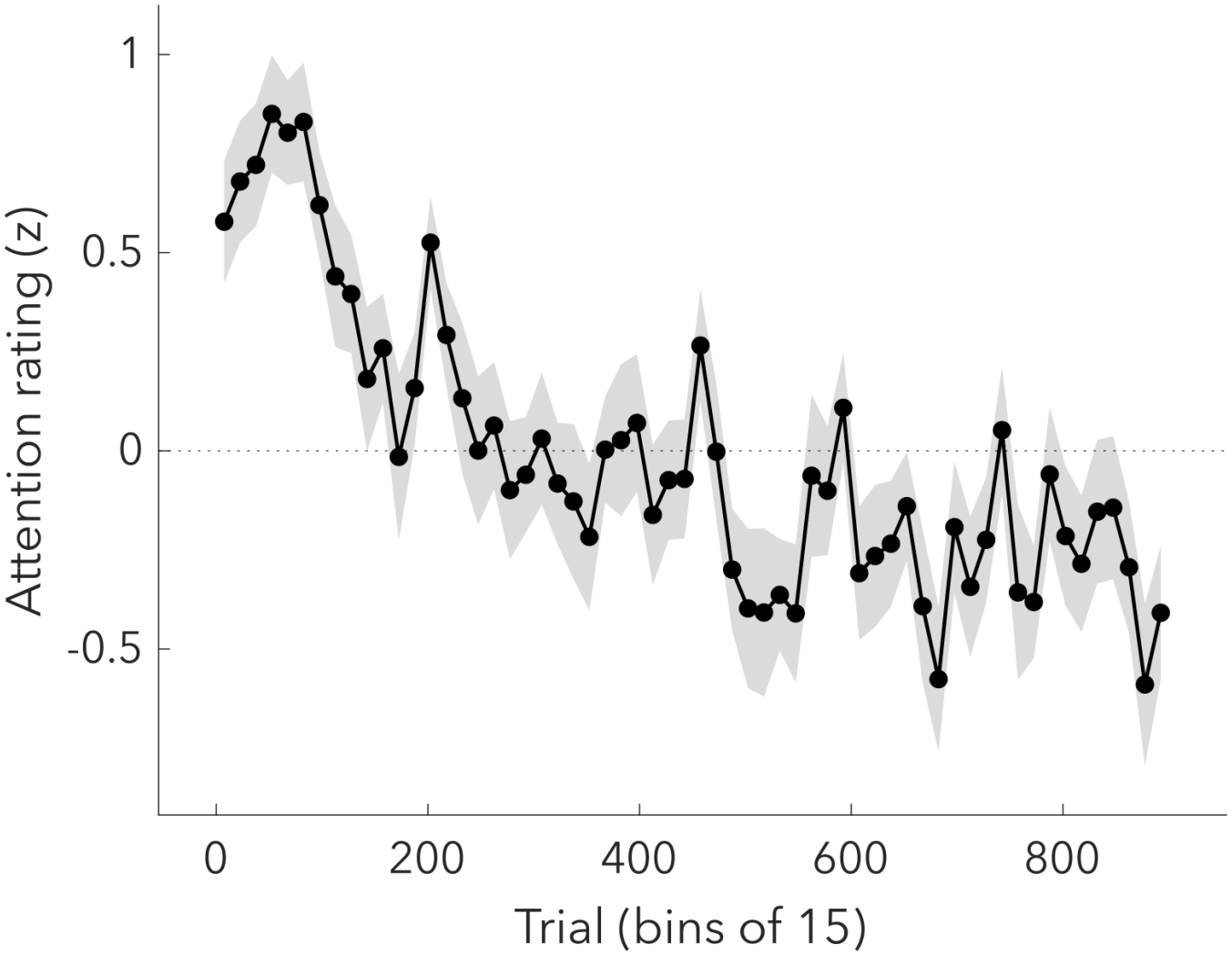
Group-average subjective attention ratings over time. Z-scored attention ratings were binned based on their corresponding trial number into bins of 15 trials. For each participant, the probe ratings within each bin were averaged. Then, group-level average was computed for each bin and represented in the plot as a black dot. The shaded band corresponds to between-participant SEM. Only participants included in the main analysis were included in the average. If a participant did not have a probe rating recorded for a specific bin, for instance due to exclusion of the trial during EEG preprocessing, they were not included in that bin average.

